# The small noncoding RNA, GadY, of the glutamate-dependent acid response is a component of the SOS response to DNA damage in *Escherichia coli*

**DOI:** 10.64898/2026.12.03.770916

**Authors:** Thalia H. Sass, Elise Wimer, Elena Delicado Dominguez, Laureen A. Murtha, Vincent A. Sutera, Susan T. Lovett

**Affiliations:** Rosenstiel Basic Medical Sciences Research Center and Department of Biology, 415 South St. MS029, Waltham, MA 02453-2728

**Keywords:** DNA repair, RecA, LexA, SspA, fluoroquinolones, glutamate decarboxylase

## Abstract

The DNA damage response of bacteria allows them to persist in unfavorable environments, including in human hosts. The SOS response of *Escherichia coli,* controlled by LexA and RecA proteins, is a well-studied stress response involving over 40 genes that promotes survival, acquisition of antibiotic resistance and spread of virulence factors. We identify here through RNA Seq experiments a new member of this response, the small RNA *gadY* that regulates acid resistance through the glutamate-dependent acid response pathway. We show using promoter luciferase fusions that the *gadY* promoter is induced by ciprofloxacin (CPX), a topoisomerase II inhibitor, in a fashion dependent on RecA, LexA repressor cleavage ability and the SspA transcription factor. We identify a potential LexA binding sequence, with the LexA box consensus sequence CTGN_10_CAG, upstream of the *gadY* promoter and show it is required for DNA damage inducibility and LexA repression of expression. Purified LexA protein binds the GadY promoter region dependent on an intact LexA box. Using a GadX-GFP fusion, we show that GadY is required for induction of GadX, a positive transcriptional regulator of the glutamate-dependent acid response, in a subpopulation of cells treated with CPX. We hypothesize that induction of GadY during replication stress promoted by DNA damage enables cells to more rapidly and robustly respond to acid challenges that might otherwise damage unreplicated DNA.

## INTRODUCTION

The “SOS response” is the coordinated DNA damage response of *Escherichia coli*, first elucidated by genetic studies in the mid 20th century. Enhanced repair capacity, genetic recombination, mutagenesis, and cell division inhibition induced by UV irradiation are co-regulated by two genes, RecA (also the strand exchange protein of homologous recombination) and LexA, a transcriptional repressor (reviewed in Maslowska et al. 2019; Chatterjee and Matheshwaran 2026). The SOS response is triggered by a variety of conditions that block DNA replication (Sassanfar and Roberts 1990), including UV light, DNA crosslinkers such as mitomycin C, alkylating agents such as methylnitronitrosoguanidine and methyl methane sulfonate, and topoisomerase inhibitors, novobiocin and the quinolones such as nalidixic acid and ciprofloxacin (Hong et al. 2009). The signal for induction is the formation of a RecA filament on single-strand DNA; this filament then promotes the self-cleavage of the LexA repressor protein, thereby inactivating its function as a repressor (Little 1991). LexA binds to specific DNA sequences, known as LexA boxes, characterized by a common motif CTGN_10_CAG found upstream of the approximately 40 genes comprising the SOS regulon in *E. coli.* These genes include those involved in DNA excision repair (*uvrABC, cho*), homologous recombination and RecA filament dynamics (*recA, ruvAB, recN, recX, dinI, rdgC*), translesion DNA synthesis (*polB, dinB, umuDC*), DNA helicases (*dinG, yoaA*) cell division and cell cycle control (*ftsK, sulA*) and the RecA/LexA circuit itself (*lexA, recA*), as well as genes with yet unknown functions.

In our RNA-Seq studies of the response to replication inhibition, both that is dependent on LexA/RecA and that is not, we noted a gene that appeared to have properties of a canonical SOS gene, that may have escaped prior notice (Sass and Lovett 2026). Its expression was induced after treatment with replication inhibitors azidothymidine (AZT) or ciprofloxacin (CPX) and was reduced in a LexA mutant (*lexA3)* lacking self-cleavage ability. We present evidence here that this gene, *gadY*, a encoding a small noncoding RNA of the glutamate-dependent acid response pathway, is indeed a gene of the SOS regulon. Its expression is inducible by several different types of DNA damage, is dependent on RecA and LexA and the presence of a “LexA box” sequence in its upstream region. We demonstrate that purified LexA protein binds this sequence in vitro by gel-shift experiments. We show that *gadY* expression is required for induction of GadX-GFP in a subpopulation of cells exposed to ciprofloxacin.

*gadY* encodes a small RNA found on the antisense strand within the *gadXW* operon (Hershberg et al. 2003; Opdyke et al. 2004). These genes are part of the glutamate-dependent response to acid stress (acid response 2, “AR2”) that promotes tolerance to strong acid challenge (Castanie-Cornet et al. 1999; Kanjee and Houry 2013) through the induction of one of two glutamate decarboxylases, GadA or GadB, that neutralize intracellular environment through the conversion of glutamate to gamma-amino butyrate (GABA) and its cellular excretion by GadC. Most functions in this response are encoded on a contiguous 15 kb DNA segment known as the “acid fitness island” (“AFI”), which includes GadA as well as positive transcriptional activators, GadE and GadX, negative transcription activator GadW, sRNAs GadF, GadY and ArrS and other genes that promote acid tolerance such as the periplasmic chaperones HdeAB (Hommais et al. 2004). The acid fitness island is generally repressed by nucleoid-binding protein H-NS (Hommais et al. 2001) and its regulation is complex. AR2 is induced strongly at the transition to stationary phase (De Biase et al. 1999; Castanie-Cornet and Foster 2001) as is GadY; its expression is dependent on the general stress response sigma factor, RpoS (Opdyke et al. 2004). GadY associates with sRNA chaperone Hfq (Opdyke et al. 2004) and base pairs with *gadXW* mRNA, where it promotes its processing and accumulation in a mechanism involving RNase III (Takada et al. 2007; Tramonti et al. 2008; Opdyke et al. 2011). In addition to *gadXW*, *gadY* may have other targets as well: *gadY* overexpression interferes with acetate production (Negrete and Shiloach 2015) and promotes conjugation through its negative regulation of *sdiA*, a LuxR-type transcriptional regulator of *E. coli* (Zhang et al. 2024). Transcription of *gadY* is regulated positively by *gadX* (Tramonti et al. 2008), and negatively by *gadW* (Tramonti et al. 2008) and *sdiA* (Ma et al. 2020).

## MATERIALS AND METHODS

### *E. coli* K-12 strains and growth

All strains used are derived from MG1655. Mutants were constructed via P1 transduction and selected for by a linked antibiotic resistance marker (Miller 1992). Antibiotic concentrations used were kanamycin (Kn, 20 μg/ml), chloramphenicol (Cm, 15 μg/ml), ampicillin (Ap, 100 μg/ml), and/or tetracycline (Tc, 10 μg/ml). The LB Lenox formulation (Miller 1992) was used for standard growth media. Minimal media contains 100 mL/L of 10x 56/2 salts (0.6 M sodium phosphate, 0.4 M potassium phosphate, 0.2% magnesium sulfate, 2% ammonium sulfate, 0.01% calcium nitrate, 0.5 μM iron sulfate) in 1 L of ddH_2_O supplemented with 0.2% glucose and 0.001% vitamin B1. Media was supplemented with the addition of 2% Bacto-agar for plates.

### RNA Seq

RNA Seq analysis was performed as previously described (Sass and Lovett 2024) for 2 log phase replicate cultures of wt (STL18703) and *lexA3* (STL22918) genotypes exposed (or not) to 150 ng/ml of CPX for 1 hour. Experimental design and sequence data are deposited in NCBI Gene Expression Omnibus (GEO) database, accession number GSE307712. Reads were mapped to the *E. coli* MG1655 reference genome (GenBank U00096.3) via the STAR RNAseq aligner 2.7.11a; reported coverage data for each nucleotide of the genome are normalized to total mapped reads of the sample of interest and plotted using ggplot2 4.0.1 and R 4.5.2. Expression differences and corrected P-values were analyzed using the R package DESeq2 1.50.2.

### Luciferase expression assays

Luminescence and OD_600_ were measured using BioTek Cytation 1 Plate Reader and Costar 96 Well Assay Plate (treated polystyrene, black plate, clear bottom) as previously described (Sass et al. 2022). Briefly, colonies were grown to log phase with aeration in LB media with appropriate antibiotics. Cultures were then inoculated in a 96-well plate at 1:100 dilution and grown for 2 hours prior to treatment with 25 or 50 ng/mL ciprofloxacin. Relative luminescence units (RLU) was calculated by normalizing the bioluminescence to the OD_600_ yielding every 15 minutes. Data are averages of independent replicate cultures.

### LexA Protein Purification

Ag1 *E. coli* (*recA1 endA1 gyrA96 thi-1 hsdR17 supE44 relA*) containing pCA24N-6XHis-LexA in (STL25385) was grown shaking in 1 liter of LB media containing chloramphenicol at 37℃. Native wild-type LexA protein was overexpressed from this isopropyl-β-D-thiogalactopyranoside (IPTG) inducible pCA24N plasmid. Cultures were grown until the OD600 reached approximately 0.6 at which time IPTG was added to 1 mM. Growth was continued for 12 hours at 37℃. Cells were then collected by centrifugation at 4800 rpm for 50 min at room temperature and concentrated 1:100 in Tris-sucrose (50 mM Tris(hydroxymethyl)aminomethane, 10% w/v sucrose, pH 7.5). Aliquots of cells were stored at -80 °C. Cell aliquots were thawed over ice, at which point DTT was added to 1 mM and lysozyme was added to 0.6 mg/ml. Cells were incubated on ice for 5 minutes. NaCl was added to 0.2 M, and cells were incubated on ice for 25 minutes. Cells were then heat shocked 3 times by incubating in a 37℃ water bath for 60 seconds and returning to ice for 60 seconds. Cells were subjected to centrifugation at 12,000 rpm at 8°C for 25 minutes, and the supernatant was collected. The extract obtained was run over a 1 ml nickel agarose column and eluted by a step gradient of elution buffer with 100 µM, 250 µM, and 500 µM imidazole. SDS-PAGE was used to identify the purest fractions, which were mixed with glycerol and stored at -20°C. Protein concentration was assayed using the Bradford reagent commercially available from Bio-Rad.

### Electrophoretic Mobility Shift Assay (EMSA)

Oligonucleotides of the 50 bp sequence upstream of the *gadY* promoter with the potential LexA box were designed, including both a wildtype sequence as well as a sequence containing a CAG → GAC mutation in the potential LexA box. Oligonucleotides were 5 ’end-labeled with Cyanine-5. Double-strand substrates were made by heating equal amounts of two complementary oligonucleotides at 100°C for 2 minutes and then cooling to room temperature slowly. Standard DNA-binding reactions contained the LexA-HIS protein as indicated, 50 pmol DNA, 10 mM Tris-HCl buffer (pH 8.0), 0.1 mM MgCl_2_, 50 mM NaCl, 5 mM dithiothreitol, 4% glycerol, and 0.07% beta-mercaptoethanol. Binding reactions were incubated at 4°C for 45 minutes and then loaded onto non-denaturing acrylamide gels composed of 6% sequencing grade acrylamide (National Diagnostics), 25 mM Tris (pH 8.0), 200 mM glycine, 2.5% glycerol, 0.5 mM DTT, 0.125% ammonium persulfate and 0.1% TEMED. Gels were pre-run in buffer consisting of 25 mM Tris (pH 8.0) and 200 mM glycine for 1 h at 4°C at 75 V. Samples were loaded and subjected to electrophoresis at 4°C at 75 V for 45 minutes. DNA was visualized using the Chemidoc “Cy5” (649 nm excitation / 667 nm emission) imaging software (Bio-Rad).

### Microscopy

Overnight cultures of assay strains were grown standing in LB. Cultures were then back-diluted and grown to early log phase before being split and treated with 150 ng/mL CPX at the indicated time period. Cultures were pelleted, washed with cold PBS, and fixed by resuspension in 100% cold methanol for at least 15 minutes at -20°C. Fixed cells were pelleted and washed twice more with PBS before plating on a 1.5 coverslip which was overlaid with a minimal media agar pad. A Zeiss LSM980 Airyscan2 confocal microscope was used to image the cells with a 63X oil objective and 488 nm laser lines yielding a pixel size of 0.04 *μ*m x 0.04 *μ*m, a Z-stack interval of 0.14 *μ*m and processed by the 3D Airyscan using the default settings in the Zen imaging acquisition software. Imaris software (11.0.1) was used to create 3D surfaces to find the mean GFP intensity and length of individual cells. Statistics were calculated in Prism GraphPad 11.

## RESULTS

We performed RNA Seq analysis, with and without a 1 hour treatment with 150 ng/ml ciprofloxacin, a toposiomerase II inhibitor that blocks DNA replication. Analysis of strand-specific coverage showed that *gadY* was induced 13-fold after 1 hour of treatment (*P* = 3.2 x 10^-17^). Relative coverage after CPX treatment in *lexA3* mutant, a non-inducible allele of *lexA*, was strongly reduced, 5.3-fold (*P* = 1.3 x 10^-10)^ to a level 1.6-fold relative to untreated cells (a level not significantly different from untreated, with *P* = 0.11). Analysis of the positive-strand coverage relative to the predicted transcriptional start and termination sites of *gadY* (Fig. 1) shows elevated RNA levels after CPX treatment, emanating from the predicted *gadY* promoter and continuing to the predicted intrinsic terminator sequence; such elevation was not seen in strains carrying the non-cleavable *lexA3* allele. We note that RNA expression from the negative-strand, antisense to *gadY* (but on the sense strand intergenic to *gadXW*), was not induced by CPX (Fig. 1); rather, its expression was somewhat reduced after CPX treatment. These results are consistent with LexA-repression of *gadY* expression, relieved after CPX treatment. Other recent RNA-Seq experiments have documented induction of *gadY* RNA by mitomycin C and by lower concentrations of ciprofloxacin (Berghoff et al. 2017; Bergum et al. 2024), although LexA cleavage-dependence of induction was not determined.

**Figure 1:**
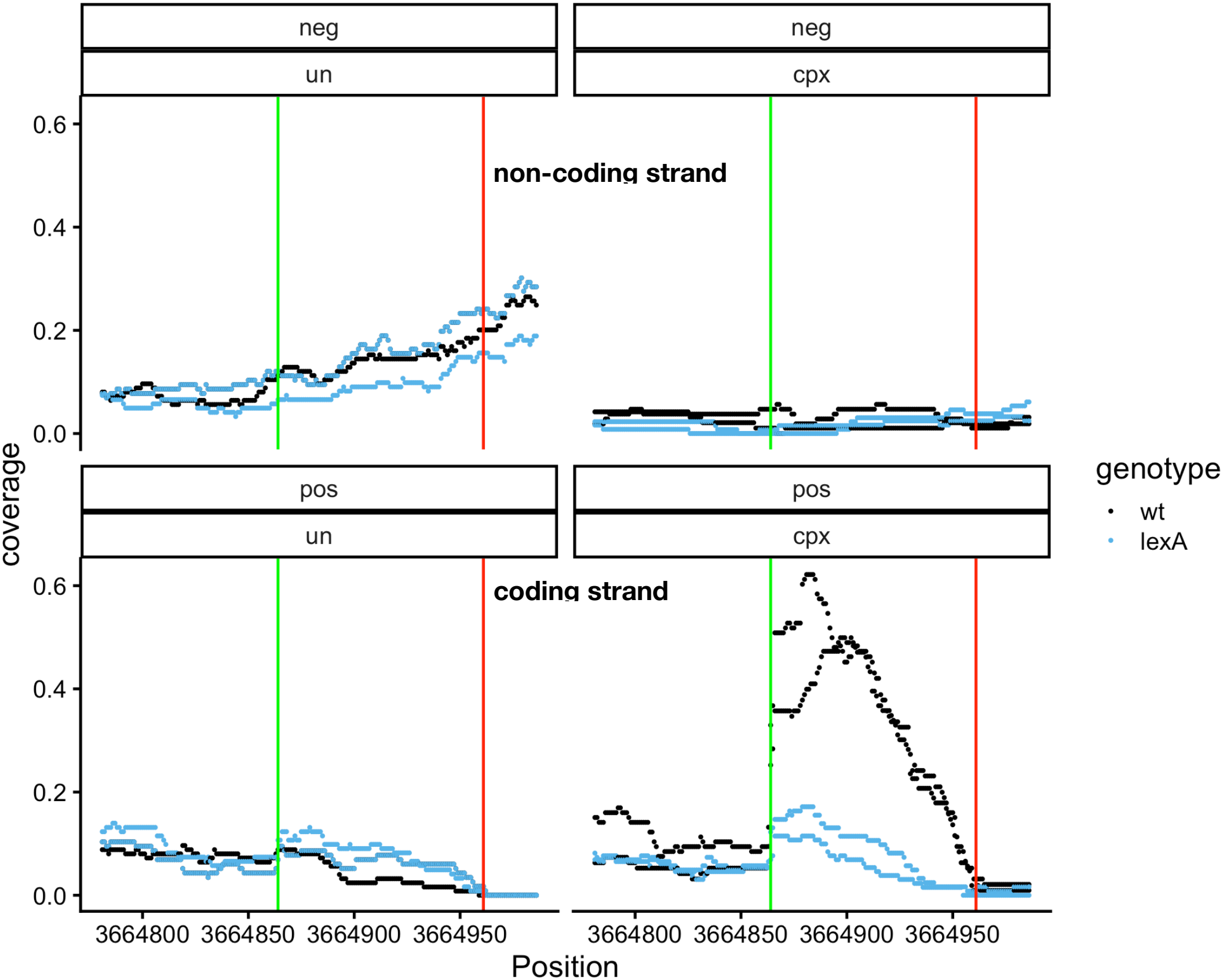
*gadY* RNA Seq coverage. Single nucleotide resolution RNA Seq coverage surrounding the *gadY* gene with the nucleotide position versus the relative coverage on both positive (pos) and negative (neg) strands in wt (black) and SOS-noninducible *lexA3* (blue) strains for both untreated (un) and CPX-treated cells. The positions of predicted *gadY* promoter (green) and terminator (red) sequences are indicated for reference.

To verify its induction by promoter fusion experiments and to allow multiple conditions and different genotypes to be more easily examined, we cloned the promoter region, 400 nt upstream of the *gadY* start site, upstream of the *Photorhabdus* luciferase operon and introduced these constructs into isogenic derivatives of strain MG1655. Light emission was monitored during the growth of the bacterial culture and normalized to OD_600_, giving relative luminescence, RLU, values. Promoter activity was detected, which increased as cells approached stationary phase. Addition of CPX gave an increase in expression in wt, but not in *lexA3* or *recA* strains in which the SOS response is rendered noninducible nor in the strain lacking the transcription factor SspA (Fig. 2A, Fig. 2B).

**Figure 2:**
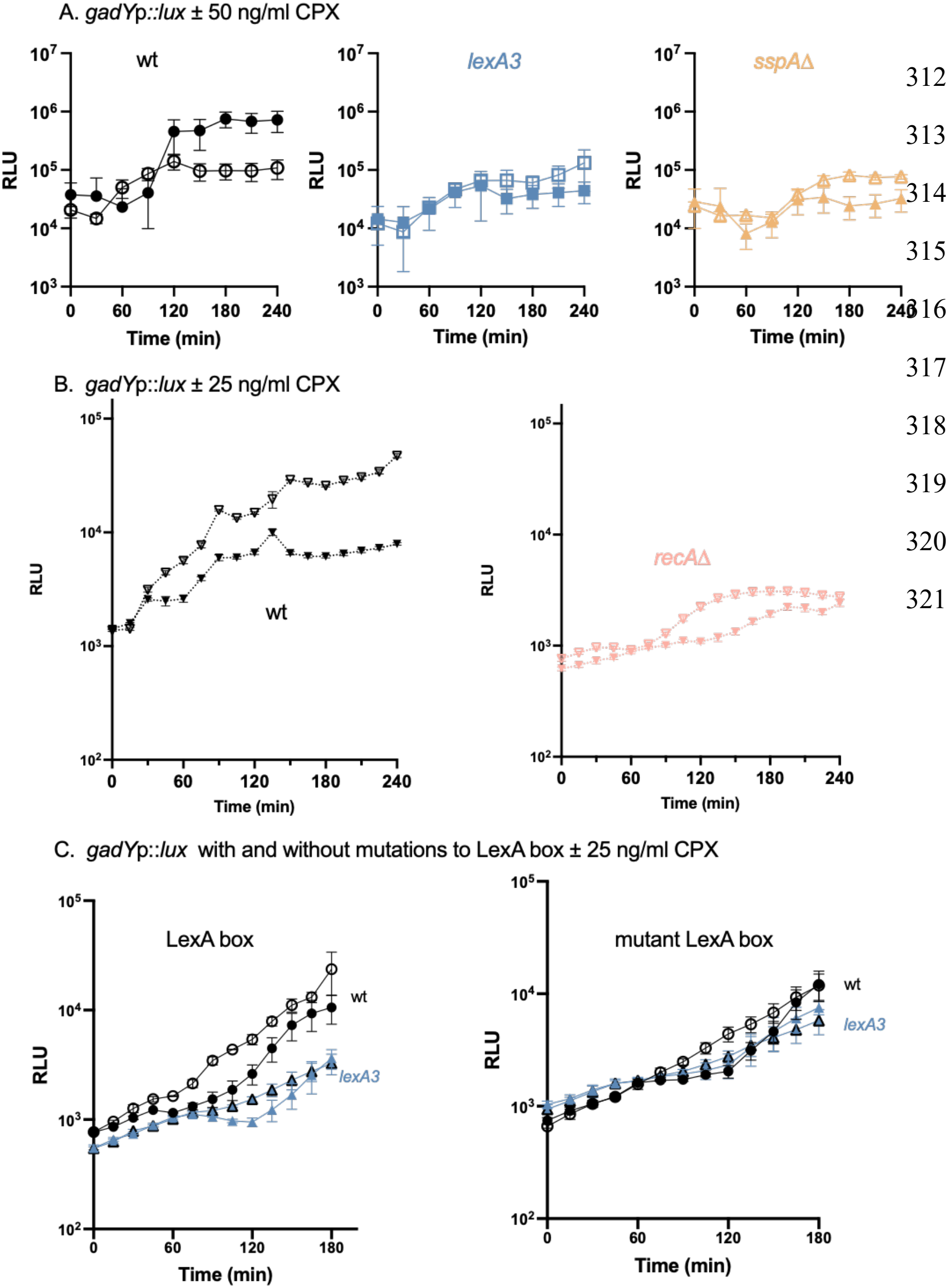
*gadY* promoter/luciferase fusion assays : A. Expression from *gadYp::luxCDABE* in wt (black)*, lexA3* (blue), and *sspA*Δ (gold) strains untreated (closed symbols) or treated with 50 ng/ml CPX (open symbols), quantified as relative luminescence units (RLU). B. Expression of *gadY luxCDABE* fusions in wt (black) or *recA*Δ mutant (pink) strains untreated (closed symbols) or treated with 25 ng/ml CPX (open symbols). C. Expression from the *gadY::luxCDABE* with an intact LexA box (left panel) or mutated LexA box (right panel) in wt (black) and *lexA3* (blue) strains, untreated (closed symbols) or after treatment with 25 ng/ml CPX (open symbols). Error bars indicate standard deviation.

Upstream of the gadY gene, -35 to the transcriptional start site, is the sequence “CTGatcttatttcCAG” which matches the LexA box consensus CTGN_10_CAG. The predicted “heterology index”, calculated in comparison to known SOS regulon LexA boxes (as in (Fernandez De Henestrosa et al. 2000; Courcelle et al. 2001) is 13.2, comparable to known SOS genes, *polB* ((Courcelle et al. 2001) and *yoaA* ((Sutera et al. 2021). This sequence upstream of the luciferase fusion was mutated to “CTGatcttatttcGAC” to destroy the potential LexA box and assayed in wt and *lexA3* backgrounds, with and without CPX addition. We found that this LexA box mutation eliminated induction in *wt* background and elevated expression in the *lexA3* strain (Fig 2C), consistent with LexA repression of the promoter. We note that expression of *gadY* promoter fusion increased as the culture approached saturation in these experiments, consistent with its known regulation by general stress response sigma factor RpoS (Opdyke et al. 2004); this nutritional response was unaffected by *lexA3, sspA*Δ or by cis-mutations to the LexA box.

The genetic properties of *gadY* promoter in the fusion experiments are consistent with its repression by LexA. To confirm this biochemically, we purified *E. coli* LexA protein and performed electrophoretic mobility shift assay (EMSA) experiments with DNA from the wt *gadY* locus or the LexA box mutant described above, with increasing amounts of LexA protein. We detected bound protein to the *wt* sequence but not the LexA box mutant (Figure 3), confirming that *gadY* is a bona fide SOS regulon gene. The primary target of *gadY* is the *gadXW* transcript, where GadY promotes mRNA cleavage and stabilization (Tramonti et al. 2008; Opdyke et al. 2011). To examine a potential role of *gadY* in regulation of the acid response after CPX treatment, we examined the expression of GadX as a GFP fusion protein. GadX is one of the regulators of the AR2 acid resistance systems and a member of the AraC/XylS family of transcription factors. It activates a number of operons of the AR2 pathway including that of *gadE*, the central regulator of the pathway, as well as *gadA* and *gadBC*. In growing *E. coli* cells, GadX expression is highly heterogeneous in the population, and pulsatile in nature, with high expression pulses in some cells lasting through multiple cell divisions (Silander et al. 2012; Sampaio et al. 2022). Because of this variability, we examined GadX-GFP expression in individual wt or *gadY* mutants cells microscopically, with and without CPX treatment in log and stationary phase cells. In wt cells, we indeed saw a variation in GadX-GFP expression, with a upward skew, consistent with prior observations of “noisy” expression. We saw a significant increase in the expression of GadX-GFP in wt after CPX treatment of log phase cells, with a 7-fold increase in mean fluorescent intensity (Fig 3A). As characteristic of cells treated with CPX, cells also filamented with an increase in mean cell length from 2.1 µm to 13.4 µm and showed RecA-GFP induction (Supp Fig 1). In cells lacking *gadY*, fewer cells exhibited increased GadX-GFP expression although we note there is *gadY*-independent induction of GadX in a few cells, indicating an alternative mechanism for induction. Stationary phase cells showed higher expression of GadX-GFP, which did not increase further after CPX exposure. As expected in the absence of cell growth, stationary phase cells showed minimal filamentation.

**Figure 3:**
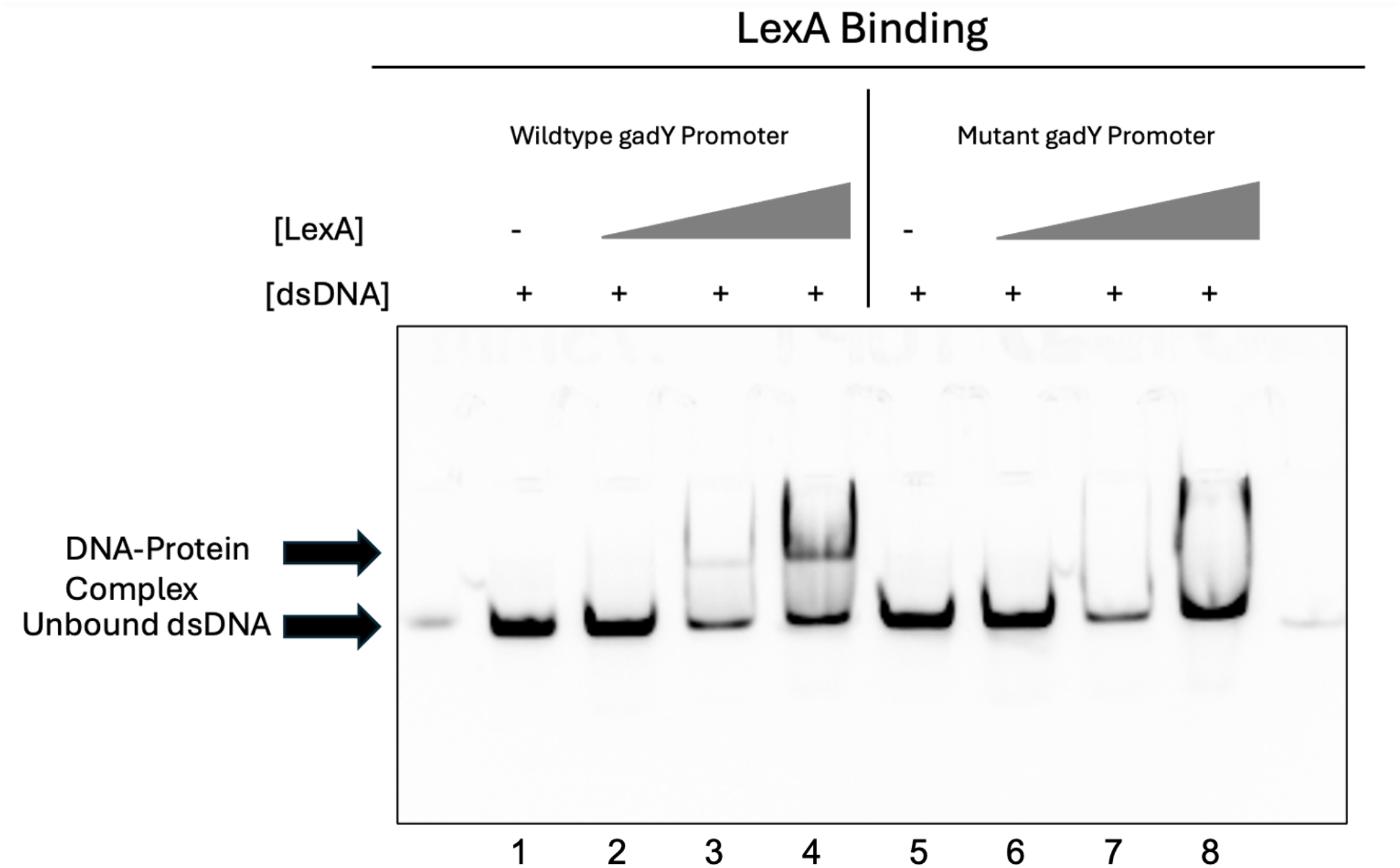
LexA protein binds the *gadY* promoter at putative SOS box: EMSA were performed with purified LexA protein (833 nM to 88.3 nM) complexed to fluorescent-labeled wt or mutated *gadY* promoter DNA substrates. Complexes were resolved on a native acrylamide gel. Assays were performed with 0.822 μM of a 50 bp double-stranded *wt gadY* promoter region substrates (lanes 1-4) and a 50 bp double-stranded *gadY* promoter with a point mutation in the potential LexA box (lanes 5-8).

**Figure 4:**
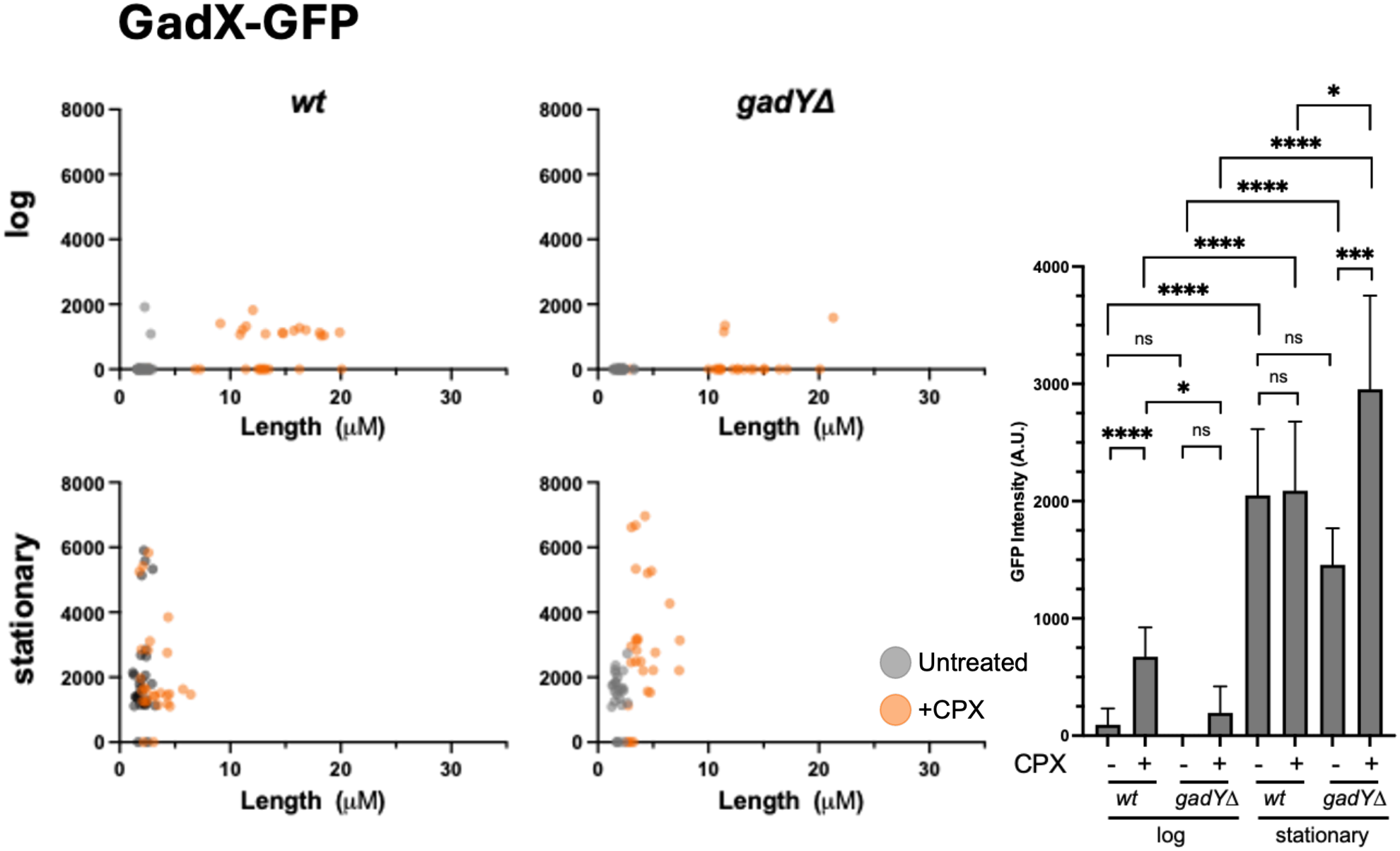
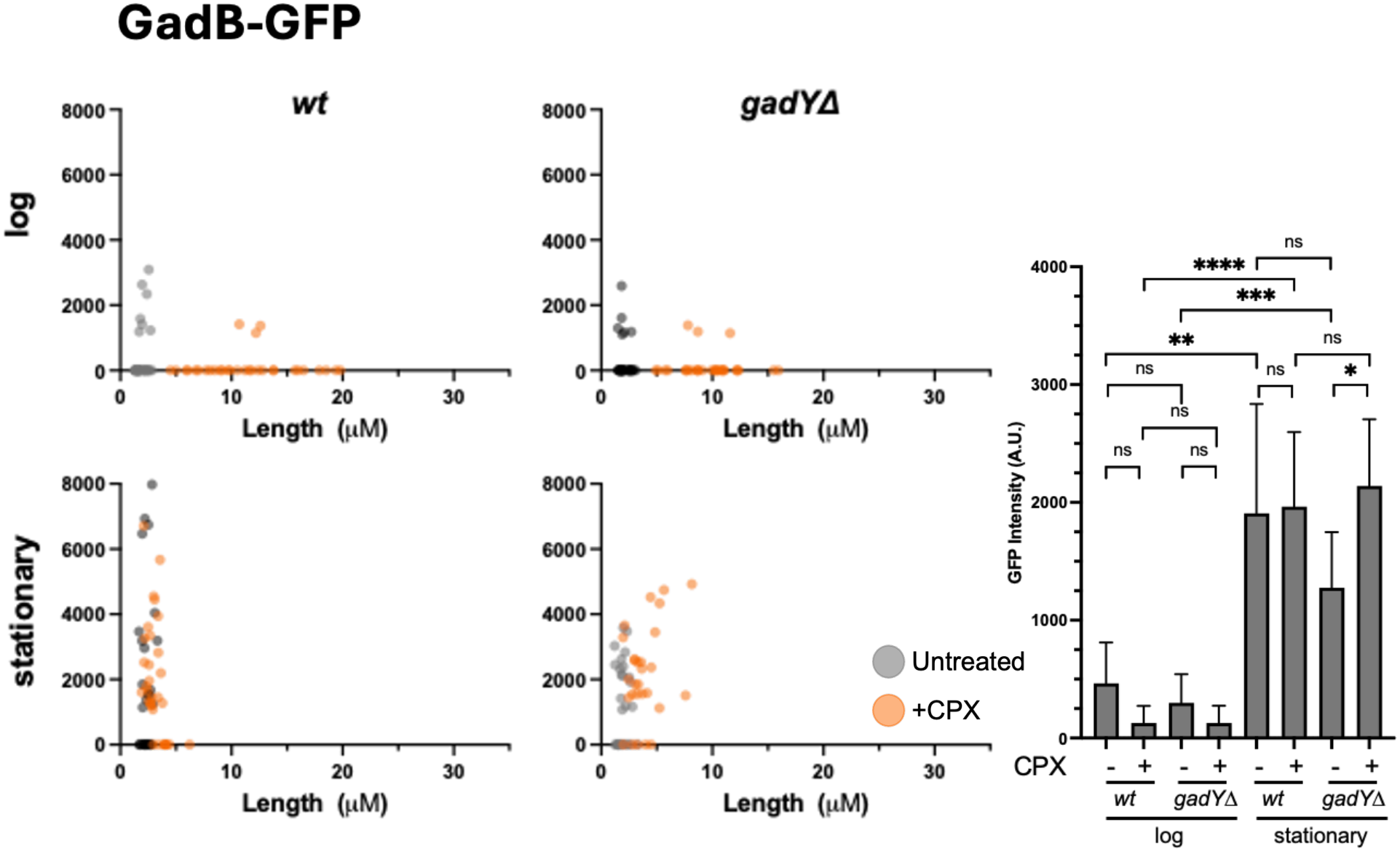
GadY positively regulates GadX during DNA damage: Cell cultures of *wt* or *gadY*Δ containing a GadX-GFP (A) or GadB-GFP (B) were grown to log phase or stationary phase, were split and untreated (gray) or treated with CPX for 2 hours (orange). The observed mean fluorescent intensity is plotted against cell length. The mean fluorescent intensity for the sample was quantified at right for statistical comparison (Mann-Whitney) with pvalues indicated: * ≤ 0.1; ** ≤ 0.01; *** ≤ 0.001; **** ≤ 0.0001; ns not significant.

Examination of GadB-GFB, a fusion to the glutamate decarboxylase, failed to show an increase in expression after CPX (Fig 3B). Therefore, an elevation of levels of GadX does not necessarily result in a full-fledged acid response with increased GadB expression.

## DISCUSSION

This work establishes the small RNA gene, *gadY*, as a bona fide member of the LexA/RecA-regulated SOS response of *Escherichia coli* K-12. It was likely missed in earlier studies because of its relatively small target size for genetic screens and the fact that most sRNA genes were not included in microarray studies that defined many damage-inducible genes. Moreover, its expression level is fairly low, it overlaps antisense to the *gadXW* operon and its LexA box is predicted to be relatively weak based on its heterology index. Nevertheless, genetic effects on the *gadY* promoter and its binding of LexA protein confirm it as a gene of the SOS response. We and others have shown that *gadY* is induced by multiple DNA damaging agents (AZT, CPX, mitomycin C) (Berghoff et al. 2017; Bergum et al. 2024; Sass and Lovett 2024); however, *gadY* does not influence plating efficiency upon chronic CPX exposure (Supp Fig. 2).

The glutamate-dependent acid response, including *gadY*, is the primary response of *E. coli* that aids survival of extreme acid pH (< 2.5) (Castanie-Cornet et al. 1999). This acid response is vital for transmission of gut-dwelling bacteria and contributes to virulence in many pathogenic species (Schumacher et al. 2023). The acid-fitness island of *E. coli*, encoding one of the *gad* decarboxylases, multiple regulatory factors including *gadY* and other sRNAs, membrane protein chaperones and multi-drug transporters, appears to have been acquired by horizontal transfer within the *E. coli/E. albertii/Shigella* clade (Bush et al. 2018), which is consistent with with its AT-rich composition and repression by nucleoid binding protein H-NS. It is activated upon entry to stationary phase and by the nonconventional EvgSA two-component system. Its expression in *Escherichia coli* O157:H7 is required for survival of acidic gastric conditions and is essential for virulence (Kailasan Vanaja et al. 2009). The *gadY* region of the O157:H7 Sakai strain (GenBank: BA000007.3) is identical to that of *E. coli* K12, including the LexA box.

The GadX regulator has been implicated in the “noisy” expression of AR2, and a corresponding tolerance for acid in the population under different growth conditions (Silander et al. 2012; Mitosch et al. 2017; Brameyer et al. 2022; Van Riet et al. 2022). Expression of the acid fitness island can have a fitness cost and is eliminated in experimental evolution of pH 4.8-adapted strains (Brameyer et al. 2020), yet is essential to survive stronger acid challenges (Castanie-Cornet et al. 1999). Hence, noisy expression may be a form of “bet-hedging” to ensure survival of a subpopulation. Higher levels of expression are correlated with better survival to subsequent acid challenge as well as to antibiotic treatments including high levels of ciprofloxacin (Mitosch et al. 2017; Sampaio et al. 2022). Single-strand DNA that accumulates in the cell because of damage or replication inhibition is known to be especially prone to acid-induced depurination (Lindahl and Nyberg 1972; An et al. 2014). Enhanced protection from deamination and acid-induced strand-breakage (Jeong et al. 2008) is a potential explanation for preemptive up-regulation of a central activator of the AR2 acid response, GadX, through GadY by DNA damage, in the absence of other canonical signals such as glutamate, acid, or starvation. Increased expression of GadY and GadX may allow cells under replication stress to more quickly and robustly activate the acid response, should acidic conditions be encountered.

**Table 1:**
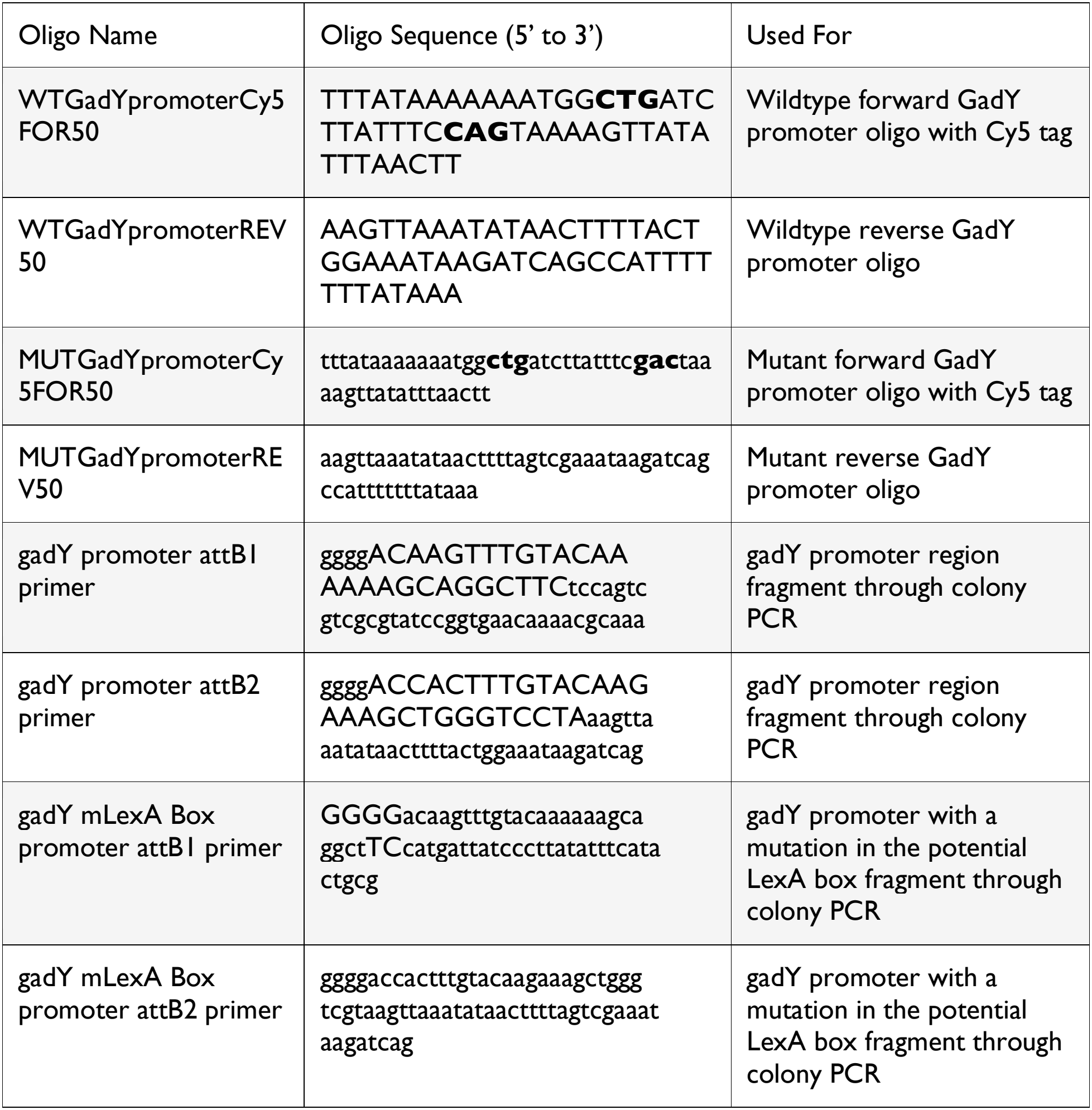
Oligonucleotide List.

**Table 2:** Strain List.

| STL # | Relevant Genotype | Antibiotic Resistance |
|---|---|---|
| 18703 | F- |  |
| 22918 | F- lexA3 malF3089::Tn10 | Tc |
| 23184 | F- recA::FRT Kn | Kn |
| 25459 | F- gadY::FRT |  |
| 25591 | F- gadX::FRT Kn | Kn |

**Table 3:**
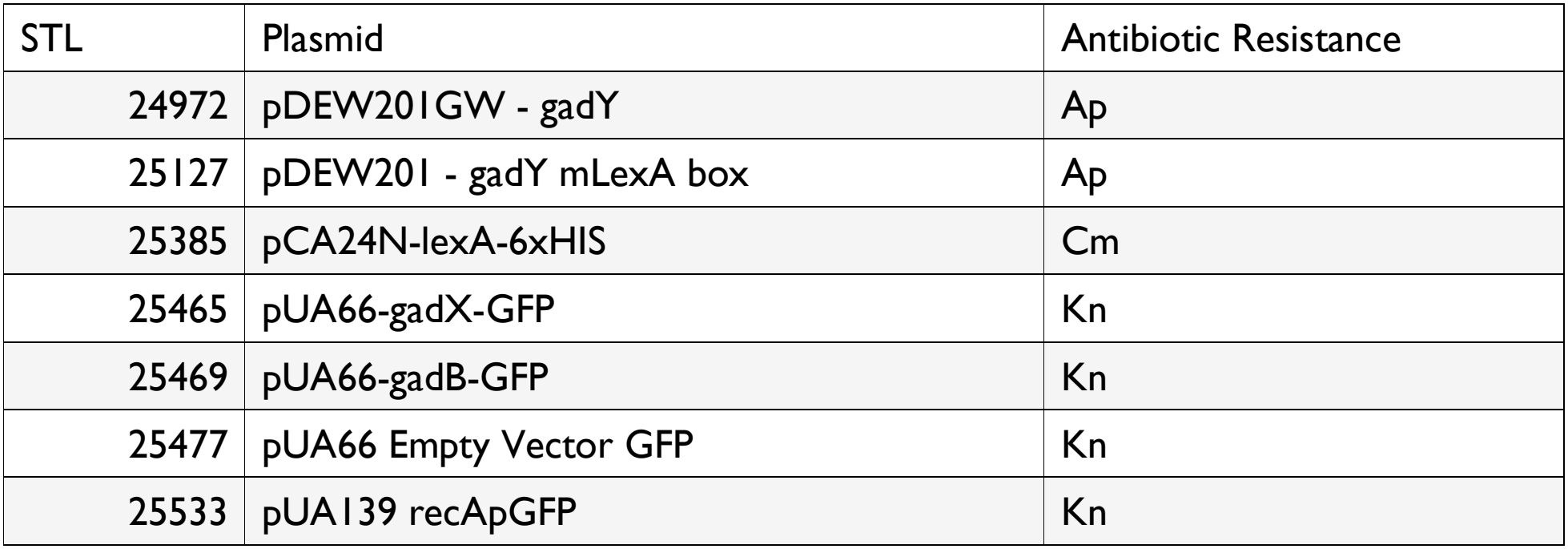
Plasmid List.

## DATA AVAILABILITY

Strains and plasmids are available upon request. Raw sequence counts, normalized counts and gene expression data are available at GEO with the accession number 307712 and experimental details at BioProject accession number PRJNA1327127.

## ACKNOWLEDGMENTS

We thank the Brandeis Light Microscopy Facility (RRID:SCR_025892) and its staff for assistance with this work and providing instrumentation. The LSM980 Airsycan2 was funded by a 2025 Massachusetts Life Sciences Center Research Infrastructure Program award.

## STUDY FUNDING

This work was supported by NIGMS grant R01GM051753 to STL.

## CONFLICT OF INTEREST

The authors declare no conflicts of interest.

---

**Supplemental figure 1:**
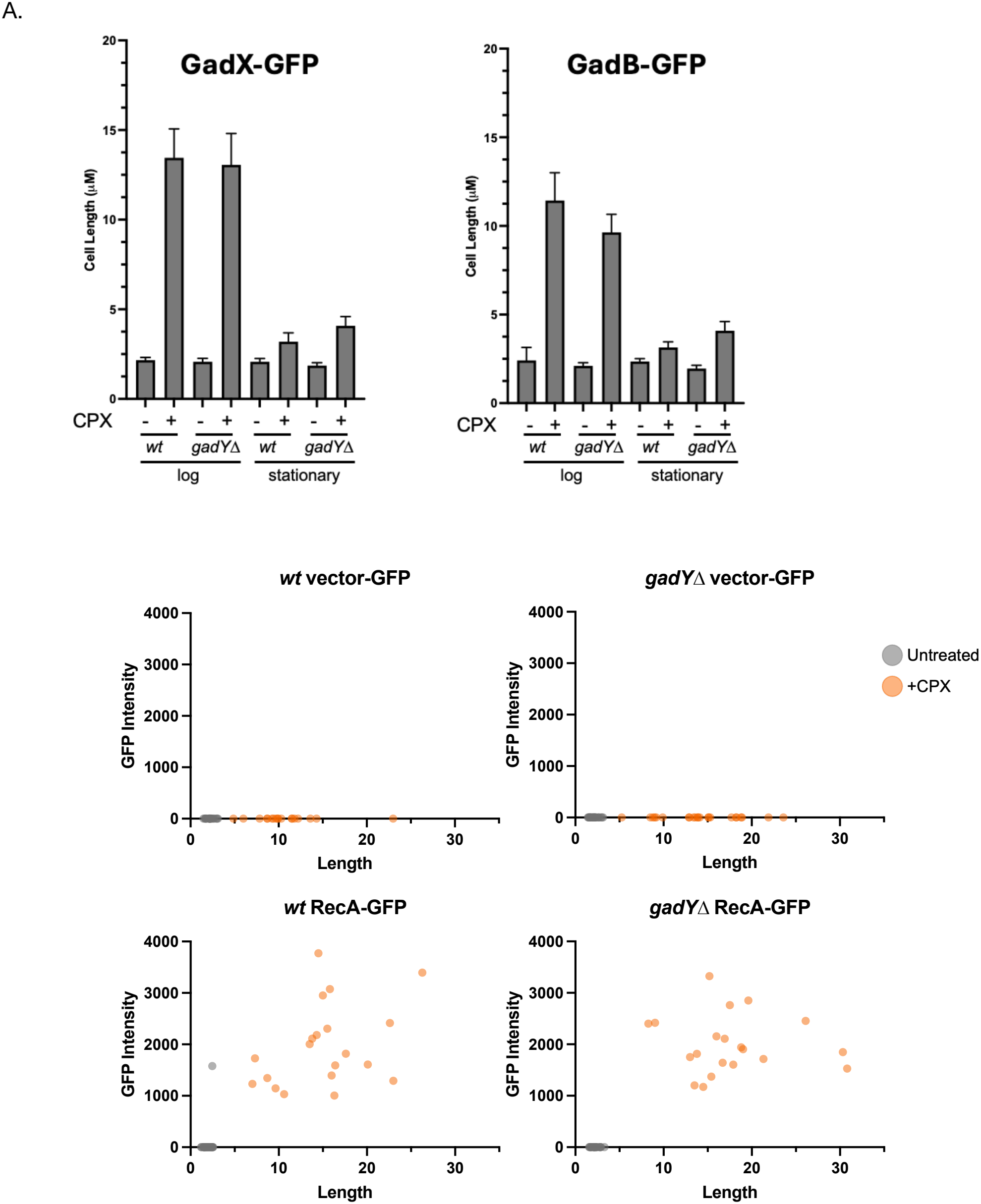
Cell filamentation and RecA expression after CPX treatment: A. Cell length was plotted for *wt* or *gadYΔ* cultures that were grown to log or stationary phase, split and treated with CPX for 2 hours. B.Vector controls exhibiting no GFP induction and the RecA-GFP induced robustly by CPX treatment in log phase cells.

**Supplemental figure 2:**
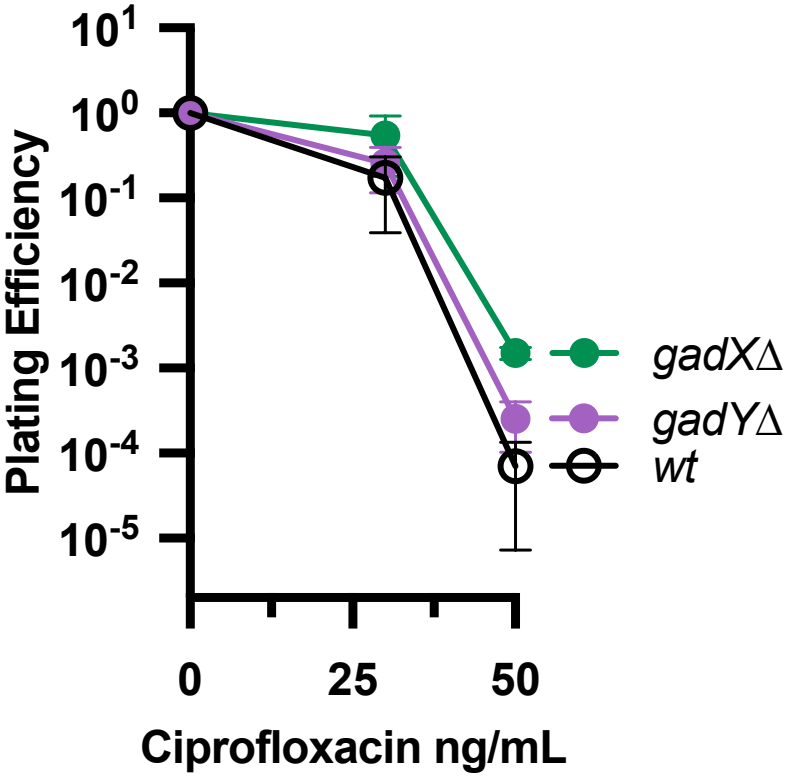
Mutations of *gadX* and *gadY* do not effect plating efficiency: *gadYΔ* (purple)*, and gadXΔ* (green) did not show a significant difference in plating efficiency when challenged with increasing concentration of chronic CPX compared to *wt* (open circles).

## Notes

### Competing Interest Statement

The authors have declared no competing interest.

